# Hemispheric weighting of mismatch responses to five speech cues: An MEG study

**DOI:** 10.64898/2026.12.29.777096

**Authors:** Rao Murali Pradyumna, Mariyappa Narayanan, Pradeep Yuvaraj, Sanjib Sinha, Ravindranadh Chowdhary Mundlamuri, Raghavendra Kenchaiah, Ajay Asranna, Lakshminarayanapuram Gopal Viswanathan, Thennarasu Kandavel, Aravind Kumar Rajasekaran

**Affiliations:** Department of Speech Pathology and Audiology, National Institute of Mental Health and Neuro Sciences (NIMHANS), Bengaluru, India; Department of Neurology, National Institute of Mental Health and Neuro Sciences (NIMHANS), Bengaluru, India; Department of Biostatistics, National Institute of Mental Health and Neuro Sciences (NIMHANS), Bengaluru, India

## Abstract

Acoustic and linguistic accounts both propose that the two hemispheres weight speech cues differently, yet few studies have tested segmental and non-segmental cues in the same listeners. Using magnetoencephalography (MEG), we recorded the magnetic mismatch negativity (MMNm) in 28 healthy right-handed adults during passive listening. A natural /pa/ standard alternated with five deviants: consonant (/ka/), vowel (/pe/), shortened duration, lower intensity and lower fundamental frequency (F0). All five deviants elicited a sensor-level MMNm. In distributed source estimates (n = 27), the lateralization index differed between deviants in the superior temporal gyrus (STG), with no detectable effect of deviant type in the inferior frontal gyrus (IFG). In STG, only duration and intensity differed in pairwise tests. The duration response was right-weighted in both regions, and its theta (4–8 Hz) intertrial phase coherence increased more in right than in left STG. A simulated offset difference did not account for the right weighting in STG, but its contribution in IFG remained uncertain. Consonant, vowel, intensity and F0 responses showed no detectable lateralization in their primary windows. In dynamic causal models of primary auditory cortex, STG and IFG in both hemispheres (n = 28), the best model for every deviant included changes in forward and backward connections bilaterally. The full model indicated stronger left-to-right coupling in primary auditory cortex for vowel, STG for duration and IFG for F0, but separately inverted models gave inconclusive evidence for lateral modulation in these deviants. During passive listening to isolated syllables, hemispheric weighting did not divide cleanly along segmental and non-segmental lines, and only duration showed clear right weighting.

## Introduction

Speech changes rapidly over time. Every syllable has its own temporal and spectral profile, which provides segmental and non-segmental cues. Segmental cues such as a consonant contrast rely on a release burst and formant transitions lasting a few tens of milliseconds, and vowel identity depends on the formant pattern of the voiced portion of the syllable. By contrast, non-segmental cues such as duration, intensity and fundamental frequency (F0) span most or all of the syllable and can mark prosody. Acoustic and linguistic accounts both propose that the left and right hemispheres weight these cues differently.

On acoustic accounts, the left auditory cortex resolves fine temporal detail and the right resolves spectral detail better (Zatorre et al., 2002). This may reflect asymmetric temporal integration windows, roughly 20 –40 ms in the left hemisphere and 150–250 ms in the right (Poeppel, 2003). Linguistic information also shows hemispheric specialization. The mismatch response to a native vowel is enhanced in the left auditory cortex (Näätänen et al., 1997), while prosodic features such as the pitch contour recruit right-lateralized dorsal and ventral temporo-frontal pathways (Sammler et al., 2015). The dual-stream model (Hickok & Poeppel, 2007) proposes that the ventral stream, which maps sounds onto meaning, is largely bilateral. The dorsal stream, which maps sounds onto articulatory representations, is strongly left-dominant. The same sound could then be weighted differently between the hemispheres depending on which stream it engages.

Acoustic and linguistic accounts of speech processing describe the same speech sound in different terms. Acoustic accounts predict left weighting for rapid consonant transitions and right weighting for spectral (vowel, F0) changes, with no clear prediction for intensity. For duration, acoustic accounts could predict either side: longer integration windows in the right hemisphere (Poeppel, 2003) would favor right weighting, whereas finer temporal resolution in the left (Zatorre et al., 2002) would favor left weighting.

Linguistic accounts predict left weighting for the segmental changes (consonant, vowel) and right weighting for changes in cues that can carry prosody (intensity, F0; Kuuluvainen et al., 2014). Their prediction for duration depends on its role: right weighting if it acts as a prosodic cue, but left weighting if it distinguishes words, as vowel length does in some languages (Kuuluvainen et al., 2014; Sorokin et al., 2010). The two accounts therefore agree on the consonant (left) and F0 (right), and neither makes a single prediction for duration. They conflict for the vowel, and only linguistic accounts predict a lateralization for intensity. Testing all five cues in a single design makes it possible to distinguish a shift specific to one cue from one shared by all. Such a design is possible with the mismatch negativity (MMN). The MMN is elicited when a sound breaks an established regularity and can be recorded without attention (Näätänen et al., 2007). Multi-feature MMN paradigms present several deviants of one standard in a single short sequence (Näätänen et al., 2004). With syllables, they yield MMNs to vowel, duration, F0 and intensity changes in adults (Pakarinen et al., 2009; Sorokin et al., 2010) and in children (Lovio et al., 2009). MMNs to consonant changes have been smaller and less consistent (Pakarinen et al., 2009).

Most multi-feature studies were designed to measure discrimination, and the studies that examined hemispheric weighting, with multi-feature or other paradigms, reported inconsistent results. With pseudowords, vowel MMNs tended to be larger on the left (Partanen et al., 2011). Duration MMNs were smaller on the left than at the midline in one study (Partanen et al., 2011) and right-weighted in German but not in Finnish listeners in another (Kirmse et al., 2008). With consonant–vowel syllables, group-average source maps showed more left-hemisphere activity for both vowel and duration changes, but the difference was not tested statistically (Sorokin et al., 2010). Consonant MMNs were almost symmetric in one study that delivered syllables to the right ear and tones to the left (Takegata et al., 2003) but larger over the left hemisphere in another (Becker & Reinvang, 2007). Non-speech sounds more often elicited right-weighted responses (Hsiao et al., 2009; Kirmse et al., 2008; Mathiak et al., 2002; Sorokin et al., 2010), although not for every type of change.

Small acoustic differences can shift auditory lateralization (Tervaniemi & Hugdahl, 2003), so differences in stimuli may account for some of this variability, as may differences in the listeners’ linguistic background. Comparing several changes of one syllable within the same listeners removes these differences. It leaves a third source of variability, the recording method. Most of the speech studies reviewed above recorded only scalp electroencephalography (EEG). The electric fields of the left and right auditory cortices spread through the head and overlap at the same electrodes, and the MMN peaks over fronto-central sites near the midline (Näätänen et al., 2007). In Sorokin et al. (2010), vowel and duration MMNs did not differ between left and right electrodes, even though the group-average source maps showed more activity in the left hemisphere. Magnetoencephalography (MEG) is less affected, because magnetic fields pass through the skull with little distortion. Sensor amplitudes still depend on head position and source orientation, however, so comparing estimated activity in matching left and right sources gives a more direct measure of hemispheric weighting. The closest MEG study tested the same five types of change in syllables and found lateralization effects when speech was compared with matched non-speech sounds, but not within the speech condition (Kuuluvainen et al., 2014). Like other source-level studies (Hsiao et al., 2009; Mathiak et al., 2002), it fitted a single dipole in each auditory cortex, so it could not assess frontal regions. It remains unclear whether distributed source estimates show different hemispheric weighting of these changes in temporal and frontal regions, and whether theta activity and connectivity follow the same pattern.

We examined the mismatch responses at the source level in three ways. The first is the source lateralization index (LI), computed from the power of the deviant-minus-standard difference wave in homologous left and right regions. The second is theta-band activity, measured as intertrial phase coherence (ITPC) and power, which can dissociate during the MMN (Fuentemilla et al., 2008). Theta phase-locking to duration changes in tones is stronger at sensors over the right than over the left temporal region (Hsiao et al., 2009), and right auditory cortex has been proposed to sample speech at the theta rate, about once per syllable (Giraud & Poeppel, 2012). If right-weighted mismatch responses reflect this sampling, theta ITPC should show the same hemispheric pattern. The third is effective connectivity. In dynamic causal modeling (DCM) of a network linking primary auditory cortex (A1), superior temporal gyrus (STG) and inferior frontal gyrus (IFG), the best models of mismatch responses included deviance-related changes in both forward and backward connections, together with changes within A1 (Garrido et al., 2008, 2009). DCM can show which connections, within and between the hemispheres, each change modulates.

In this MEG study, a natural /pa/ standard alternated with five deviants: two segmental changes, in the consonant (/ka/) and the vowel (/pe/), and three non-segmental changes made to the standard token, in duration, intensity and F0. We asked (1) whether the source LI differed across the five deviants, (2) whether theta ITPC showed a matching hemispheric pattern, and (3) which connections in the A1–STG–IFG network each change modulated.

## Methods

### Participants

Thirty healthy adults were recruited as part of a larger study. All participants were right-handed, as assessed with the Edinburgh Handedness Inventory (Oldfield, 1971), and had normal hearing on pure-tone audiometry. Participants with a history of neurological/psychiatric illness, substance abuse, nicotine dependence or formal musical training were excluded, as were those who were pregnant or claustrophobic. Two participants were excluded: one withdrew immediately before the recording and the other could not complete the full test protocol. The final sample included 28 participants (13 females and 15 males; mean age: 30.64 ± 9.17 years, age range: 18–54). Their native languages were Kannada (n = 16), Tamil (n = 4), Hindi (n = 3), Telugu (n = 3) and Bengali (n = 2). Written informed consent was obtained from each participant and the study was approved by the Institute Ethics Committee (Ref No. NIMHANS/43rd IEC (BS & NS DIV)/2023).

### Stimuli

A young adult female speaker produced the natural syllables (/pa/, /ka/ and /pe/) in a neutral voice with minimal inflectional variation, and the recordings were captured at 44.1 kHz (16-bit) in a sound-treated booth using the Computerized Speech Lab 4500 (KAYPENTAX, USA). The speaker read the syllables from text, in which the vowels were written in their short form. The stimuli were amplitude-normalized, and the duration of each syllable was kept at 167 ms. /pa/ was the standard, and /ka/ (consonant) and /pe/ (vowel) were its segmental deviants. Three non-segmental deviants were constructed from the standard (/pa/) using Praat (Boersma & Weenink, 2021) and Audacity (Audacity Team, 2022). The duration deviant was /pa/ truncated to 127 ms. The intensity deviant was /pa/ presented at 7 dB lower, and the F0 deviant was /pa/ with its F0 lowered by 8%. One token represented each syllable so that the repeating /pa/ standard maintained a fixed acoustic baseline for both segmental and non-segmental deviants (Näätänen et al., 2004; Pakarinen et al., 2009). The deviance onset was 0.5 ms for the consonant (burst spectrum); for the vowel, 10.5 ms (voicing onset); for duration, 122.4 ms (start of the shortened token’s offset ramp); for intensity, 0.3 ms; and for F0, 10.5 ms (F0 at the first voiced sample).

The consonant and vowel deviants altered the segmental identity of the syllable, whereas the duration, intensity and F0 deviants altered an acoustic property of the same token. Duration, intensity and F0 are prosodic cues, and each was changed separately while the consonant and vowel stayed the same. Because the five changes became audible at different times, from sound onset for the intensity change to the start of the offset ramp for the duration change, each response was measured from its own deviance onset. This aligns the responses with the change itself.

### Procedure

Stimuli were presented binaurally through ER-3A insert earphones at 75 dB SPL using STIM2 software. Two runs per participant were acquired and each run had 1,000 stimuli, presented after an initial train of ten standard stimuli that was not analyzed. Standards (probability .50) and deviants (probability .10 each) then alternated (Optimum-1 paradigm; Näätänen et al., 2004), so that every deviant was preceded by a standard and no deviant type was repeated in succession. The stimulus onset asynchrony (SOA) was 650 ms. An auditory stimulus presentation delay of 56 ms was measured and used to correct trigger timings in the analysis.

During the recording, the participants watched a silent video of a cricket match. Each video was cropped to match approximately one run length. Participants were instructed to focus on the video and ignore the auditory stimuli. They counted the number of boundaries (a scoring shot in cricket) and reported the count at the end when prompted. All participants performed within ±2 of the true count.

### MEG and MRI acquisition

MEG was performed using a whole-head MEGIN Neuromag® TRIUX system (204 planar gradiometers and 102 magnetometers) in a magnetically shielded room. The sampling rate was 2 kHz and the online bandpass filter was set at DC to 660 Hz. Prior to the recording, the fiducial points and head shape were digitized using Polhemus FASTRAK (USA). The participants sat upright with their head straight and positioned inside the MEG helmet, hands on a tray, and were facing a display screen about 100 cm away. Individual T1-weighted magnetization-prepared rapid gradient-echo (MPRAGE) images were acquired on 3T magnetic resonance imaging (MRI) scanners (1 mm isotropic) for anatomical coregistration.

### Preprocessing

MEGIN MaxFilter™ software was used to perform offline preprocessing which included temporal signal-space separation (tSSS; Taulu & Simola, 2006). Subsequent processing used MNE-Python 1.12.1 (Gramfort et al., 2013; Larson et al., 2026). The data were bandpass filtered (1–100 Hz), notch-filtered (50 and 100 Hz) and resampled to 250 Hz. Ocular and cardiac artifacts were identified and removed using extended infomax independent component analysis (ICA; 20 components; Lee et al., 1999) and automatic classification by MEGnet-neuro v0.3.5 (Stout, 2026), an implementation of MEGnet (Treacher et al., 2021). The automatic labels were also visually inspected. The data were then epoched (−1500 to 1500 ms) and autoreject (Jas et al., 2017) was applied to identify and repair or reject bad epochs per run. When each participant’s runs were combined, a median of 97.6% of epochs (range across participants: 86.4–100%) were retained, with an average of 6.3 sensors repaired locally per epoch. For each deviant, an equal number of standards was selected within each run, choosing those closest in time to the deviants. Within a participant, run averages were weighted by number of epochs. Three of the 28 participants had only one usable run (a data-saving error or a failed tSSS process). Only the planar gradiometers were analyzed, because they are most sensitive to sources directly beneath them and less sensitive to distant noise.

### MMNm identification and analysis windows

The magnetic MMN (MMNm) was identified at the sensor level in the difference waveform (deviant − standard). For each gradiometer pair, the two signed difference waveforms were combined by root sum of squares (RSS), and global magnitude was the RSS averaged over the 102 pairs. Each deviant’s 100-ms analysis window (±50 ms) was centered on the peak of the RSS over all 204 gradiometers in the grand-average difference wave, between 100 and 250 ms after deviance onset. From stimulus onset, the analysis windows for the consonant, vowel, duration, intensity and F0 deviants were 130–230, 98–198, 242–342, 150–250 and 170–270 ms, respectively. Because the duration deviant matched the standard for its first 122 ms, its window was later than those of the other deviants. The same windows were used for sensor amplitude, source lateralization and time-frequency analysis. This RSS carries no left–right information, so centering the windows on its peak does not favor any hemispheric outcome.

### Source estimation

Each participant’s T1-weighted MRI was reconstructed with FastSurfer (Henschel et al., 2020). MNE’s automated coregistration was then applied. The forward model used an oct6 (4,098 vertices per hemisphere) cortical source space with a single-layer (inner skull) boundary-element model. Sources were estimated using exact low-resolution electromagnetic tomography (eLORETA; Pascual-Marqui et al., 2011) with a pre-stimulus (−100 to 0 ms) noise covariance and regularization of λ² = 1/9 for evoked responses and λ² = 1 for single trials. The orientation constraint was loose (0.2), with depth weighting of 0.8; evoked responses used the magnitude of the source vector (|J|), and single trials the component normal to the cortical surface. One participant was excluded from the source-level analyses because the lateral scalp was truncated by the MRI field of view, preventing accurate MEG–MRI coregistration (thus, n = 27). The Desikan–Killiany–Tourville (DKT) parcellation was obtained for each participant (Klein & Tourville, 2012). Evoked |J| maps were then morphed to the fsaverage template (Fischl et al., 1999). The MMN |J| map, used for the source maps and the latency measures, was the magnitude of the source estimate of the difference wave, |J(deviant − standard)|. Separately, the deviant-versus-standard comparison in each ROI tested |J| of the deviant against |J| of its matched standard; because both had equal trial counts, they shared the positive noise floor of |J|. STG (DKT superior temporal label) and IFG (pars opercularis and pars triangularis combined) were the regions of interest (ROIs), giving four ROIs, two in each hemisphere (based on Garrido et al., 2008; Rinne et al., 2005). The LI was computed from difference-wave power |J(deviant − standard)|², averaged over ROI vertices and over the deviant-specific analysis window, as LI = (L − R)/(L + R). For latency measures, difference waves for some deviants did not consistently exhibit a single well-defined peak; latency was quantified using the 50% fractional-area method (Kiesel et al., 2008). It was applied to the baseline-corrected (−100 to 0 ms) MMN |J| in the 100–250 ms interval after deviance onset.

### Time-frequency analysis

Theta (4–8 Hz) activity was analyzed in the deviant-specific windows (Fuentemilla et al., 2008; Hsiao et al., 2009). The single-trial ROI signals were averaged over each ROI’s vertices after sign-flipping vertices with opposite orientation. Morlet wavelets (3–45 Hz, 1 Hz steps, max(3, f/2) cycles) were applied over the ±1500 ms epochs. Power was expressed as percentage change from baseline (−100 to 0 ms), while ITPC was computed without baseline correction.

### Dynamic causal modeling (DCM)

DCM (David et al., 2006) was run in SPM12 (revision 7771; Litvak et al., 2011; Penny et al., 2007; Wellcome Centre for Human Neuroimaging, 2020) for each deviant and its matched standard (0–450 ms after stimulus onset). The default Hanning taper was not applied, so that the late duration response (242–342 ms) was weighted like the others, and the window ended before the next stimulus (650 ms). Subject-level inversions were run with SPM12 (MATLAB Runtime R2019b) and group-level analyses with SPM12 in GNU Octave 11.3. Six sources were defined based on previous literature involving MMN DCM networks (Garrido et al., 2008, 2009): bilateral A1, STG and IFG. The sources were modeled as equivalent current dipoles with fixed locations at Montreal Neurological Institute (MNI) coordinates and estimated orientations: A1 (−42 −22 7; 46 −14 8), STG (−61 −32 8; 59 −25 8) and IFG (−46 20 8; 46 20 8). We used the SPM template mesh (Henson et al., 2009; Mattout et al., 2007), coregistered to each participant’s digitized head shape, with a single-shell forward model. Unlike in those studies, the template was not warped to the individual MRI, so all 28 participants could be included.

The evoked responses to the standard and the deviant were modeled. The auditory input entered left and right A1, with separately estimated weights for the two hemispheres. Sources were connected forward (bottom-up; A1 → STG → IFG), backward (top-down; IFG → STG → A1) and laterally between homologous regions (A1–A1, STG–STG, IFG–IFG; Cope et al., 2022; Schofield et al., 2009). The full model included eight forward and backward connections and six lateral connections (three pairs, both directions). Deviance-related changes within a source were not modeled. Reduced models were obtained by Bayesian model reduction (Friston et al., 2016): models with no or partial lateral modulation (from the full model), and forward-only, backward-only, left-only and right-only models (from a separately inverted model without lateral modulation). These models were compared using random-effects Bayesian model selection (Rigoux et al., 2014). The free energy of the full model was also compared with that of the separately inverted model. Vertical (forward and backward) and horizontal (lateral) modulations of the full model were then tested as separate families, each with parametric empirical Bayes (PEB) and Bayesian model reduction and averaging (Zeidman et al., 2019), and deviants were compared pairwise within each family with PEB-of-PEBs.

### Statistical analysis

All t and permutation tests were two-tailed (α = .05). Repeated-measures ANOVAs were Greenhouse–Geisser corrected (Greenhouse & Geisser, 1959) with corrected degrees of freedom reported; significant ANOVAs were followed by Holm-corrected pairwise comparisons (Holm, 1979), and ANOVAs run in both regions were also Holm-corrected across the two regions. Effect sizes are reported as Cohen’s dz and partial η², with 95% confidence intervals for principal effects.

At the sensor level, signed difference waves across the 204 gradiometers were tested with spatial threshold-free cluster enhancement (TFCE; 10,000 sign-flip permutations; FWE-corrected p < .05; Smith & Nichols, 2009). Noise biases RSS upward, so RSS was compared across deviants (means of 177–178 trials per participant) and was not tested against zero. One-way repeated-measures ANOVAs compared deviants on global sensor magnitude, source latency, log10-transformed difference-wave power (right-skewed), and LI per region. Paired t tests compared each deviant with its matched standard on ROI |J|, theta ITPC, and theta power (Benjamini–Hochberg FDR, q < .05, across the four ROIs per deviant; Benjamini & Hochberg, 1995), and one-sample t tests compared LI against zero (BH-FDR across the two regions per deviant). Latency differences were tested with paired t tests between STG and IFG (Holm across 10 comparisons) and between hemispheres (Holm across five deviants per region), plus a Deviant × Hemisphere ANOVA per region. Theta asymmetry was tested with Deviant × Hemisphere ANOVAs per region and left–right paired t tests (BH-FDR across five deviants per region). Secondary LI analyses examined the LI time course (100-ms windows, 20-ms steps, centers 50–390 ms; Figure S1; BH-FDR across window centers per deviant) and all deviants and matched standards in the duration window (242–342 ms; vs. zero with BH-FDR across five deviants or five standards per region; each deviant vs. duration with paired t tests, Holm across four comparisons per region). To estimate the contribution of offset responses, we shifted each participant’s standard response 40 ms earlier. Subtracting the original standard from this shifted response simulated an offset difference without a mismatch response. Subtracting the shifted standard from the duration deviant gave a difference wave with aligned offsets. The LI of the offset-aligned response was tested against zero, and the LI of the duration response was compared with that of the simulated offset difference (two-tailed t tests, uncorrected).

Jeffreys–Zellner–Siow (JZS) Bayes factors (r = .707; Rouder et al., 2009) were computed for the primary asymmetry tests (LI vs. zero, left–right theta, and pairwise ITPC asymmetry). BF₁₀ > 3 was taken as moderate evidence for an effect and BF₀₁ > 3 as moderate evidence for the null. DCM comparisons report expected model frequencies, protected exceedance probabilities (pxp), and Bayesian omnibus risk (BOR; Rigoux et al., 2014). For PEB and PEB-of-PEBs contrasts, posterior probability (Pp) > .95 indicated strong evidence and > .75 positive evidence. We did not infer a specific causal or predictive-coding mechanism from these contrasts. No a priori sample-size calculation was performed; at n = 27, two-tailed t tests had 80% power for dz ≥ 0.56. Source LI and theta ITPC tests were planned; the LI time course, duration-window LIs, offset-alignment checks and between-deviant DCM contrasts were secondary.

## Results

The MMNm to each of the five deviants (consonant, vowel, duration, intensity and F0) was first identified at the sensor level. The source-level results follow: the latency of the response in each ROI, its source distribution, its lateralization, theta dynamics and effective connectivity.

### Sensor-level mismatch responses

All five deviants elicited a significant MMNm (spatial TFCE, p < .01; Table 1; Figure 1). The number of significant gradiometers ranged from 122 of 204 for the vowel to 23 for the F0 deviant (intensity 106, duration 101, consonant 71).

**Figure 1.**
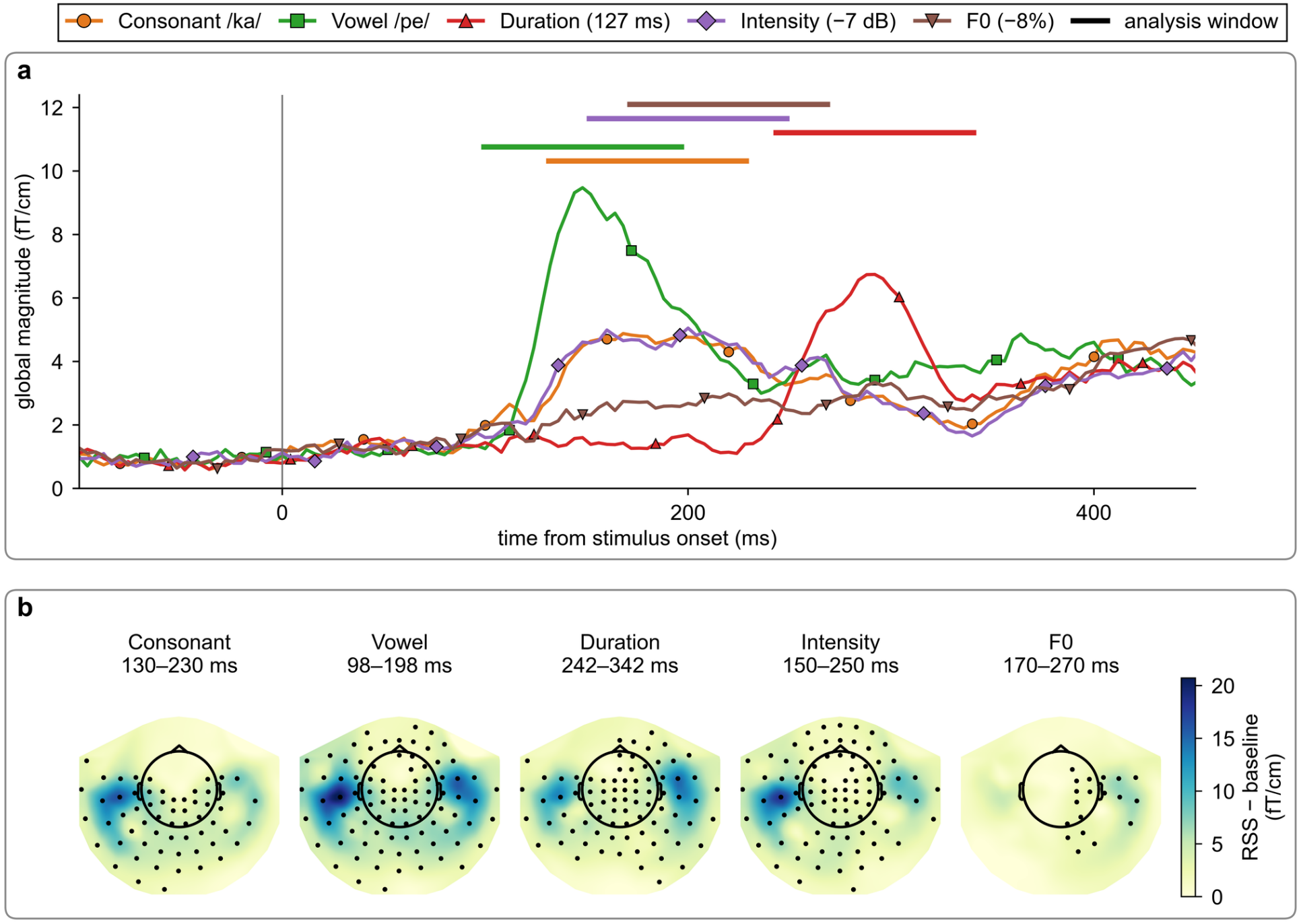
Sensor-level mismatch responses (planar gradiometers). (a) Global magnitude of the grand-average difference wave. Bars: deviant-specific analysis windows. (b) Spatial distribution of the difference-wave magnitude (RSS minus the pre-stimulus level) in each deviant’s window. Black dots: sensor positions with at least one gradiometer significant in the spatial TFCE test.

**Table 1.** Sensor-level mismatch responses.

| **Deviant** | **Analysis window (ms)** | **Significant gradiometers (of 204)** | **Global magnitude (fT/cm)** |
|---|---|---|---|
| Consonant | 130–230 | 71 | 9.2 |
| Vowel | 98–198 | 122 | 10.7 |
| Duration | 242–342 | 101 | 9.5 |
| Intensity | 150–250 | 106 | 9.3 |
| F0 | 170–270 | 23 | 8.2 |

*Note. Window: ±50 ms around the peak of the RSS over all 204 gradiometers (grand-average difference wave) 100–250 ms after deviance onset, in time from stimulus onset. Significant gradiometers: one-sample spatial TFCE (10,000 permutations); p < .01 for all deviants. Magnitude: group-mean RSS of the difference wave. Values are higher than in Figure 1a because RSS was computed for each participant before averaging. n = 28.*

Global magnitude differed between deviants (F(2.88, 77.8) = 10.05, ε = .72, p < .001, η²p = .27; Table 2). The vowel response was the largest: it was larger than the consonant, intensity and F0 responses (Holm p ≤ .012), though not reliably larger than the duration response (Holm p = .063). The F0 response was the smallest: it was smaller than the vowel and duration responses (Holm p ≤ .002), but not reliably smaller than the consonant or intensity responses (Holm p ≥ .078). The consonant, duration and intensity responses did not differ from one another (Holm p = 1.00).

**Table 2.** Repeated-measures ANOVAs across the five deviants.

| **Measure** | **STG** |  |  | **IFG** |  |  |
|  | **F (df)** | **η<sup>2</sup>p** | **p** | **F (df)** | **η<sup>2</sup>p** | **p** |
|---|---|---|---|---|---|---|
| Global magnitude (sensor) | **F(2.88, 77.8) = 10.05, η<sup>2</sup>p = .27, p < .001** |  |  |  |  |  |
| LI | **4.99 (3.30, 85.7)** | **.16** | **.005** | 1.90 (2.96, 77.1) | .07 | .137 |
| Latency | **17.29 (3.06, 79.5)** | **.40** | **< .001** | **8.76 (3.44, 89.5)** | **.25** | **< .001** |
| Latency: Deviant × Hemisphere | 0.88 (2.73, 70.9) | .03 | .856 | 0.96 (3.54, 92.2) | .04 | .856 |
| Power (log10) | **16.53 (3.43, 89.2)** | **.39** | **< .001** | **10.80 (3.25, 84.6)** | **.29** | **< .001** |
| Theta ITPC: Deviant | **8.54 (2.67, 69.5)** | **.25** | **< .001** | **3.80 (2.80, 72.8)** | **.13** | **.016** |
| Theta ITPC: Deviant × Hemisphere | **4.96 (2.67, 69.3)** | **.16** | **.010** | 1.23 (3.46, 90.0) | .05 | .303 |
| Theta power: Deviant | **7.23 (2.09, 54.3)** | **.22** | **.003** | 1.52 (3.23, 84.0) | .06 | .212 |
| Theta power: Deviant × Hemisphere | 1.32 (1.97, 51.1) | .05 | .554 | 0.49 (3.49, 90.8) | .02 | .717 |

*Note. Greenhouse–Geisser corrected df. p: corrected by Holm’s method over the two regions (sensor: one test). LI: (L − R)/(L + R) of difference-wave power. Latency: 50% fractional area of \|J\|, averaged over hemispheres. Power: log10 of difference-wave \|J\|<sup>2</sup>, averaged over hemispheres. Theta measures: deviant minus matched standard; Deviant × Hemisphere: ANOVA of the left − right difference. Sensor n = 28; source n = 27. Bold: p < .05.*

### Source-level MMNm latency

Latency was measured as the 50% fractional-area latency of the difference-wave magnitude in each ROI, from each deviant’s own deviance onset. Averaged over the hemispheres, STG and IFG latencies differed by about 5 ms or less within each deviant: vowel 167 and 172 ms, duration 174 and 176 ms, F0 181 and 181 ms, intensity 183 and 180 ms, and consonant 184 and 185 ms (STG and IFG). Within a single hemisphere, the largest difference was 7 ms (consonant, right). No STG–IFG difference survived correction. Between deviants, latency differed in STG (F(3.06, 79.5) = 17.29, ε = .76, η²p = .40) and IFG (F(3.44, 89.5) = 8.76, ε = .86, η²p = .25; both p < .001; Table 2). The vowel response was earlier than the consonant, intensity and F0 responses in both regions (Holm p ≤ .003), but not earlier than the duration response (Holm p ≥ .08). The duration response was earlier than the consonant response in both regions (Holm p ≤ .009) and earlier than the intensity and F0 responses in STG (Holm p ≤ .037). The consonant, intensity and F0 latencies did not differ from one another (Holm p ≥ .21). Latencies did not differ between the left and right hemispheres for any deviant in either region (Holm p ≥ .31; Deviant × Hemisphere Holm p = .856 in both regions; Table 2).

### Source distribution

Source reconstruction placed the MMNm sources in or near the left and right STG for every deviant (group-mean peaks at MNI x = ±51–58, y = −27 to −5, z = −6 to +1; Figure 2a). The only exception was the left peak of the F0 response, which lay lower (z = −21), near the middle temporal gyrus. Within the STG and IFG ROIs, no deviant’s |J| differed from that of its standard after correction (q ≥ .11). Difference-wave power (log10) differed between deviants in both STG (F(3.43, 89.2) = 16.53, ε = .86, p < .001, η²p = .39) and IFG (F(3.25, 84.6) = 10.80, ε = .81, p < .001, η²p = .29; Holm p < .001 over the two regions; Table 2). In both regions the vowel response was the strongest (Holm p ≤ .014 against each other deviant). In STG, the F0 response was also weaker than the consonant, duration and intensity responses (Holm p ≤ .024). No other pair differed (Holm p ≥ .51 in STG and ≥ .90 in IFG).

**Figure 2.**
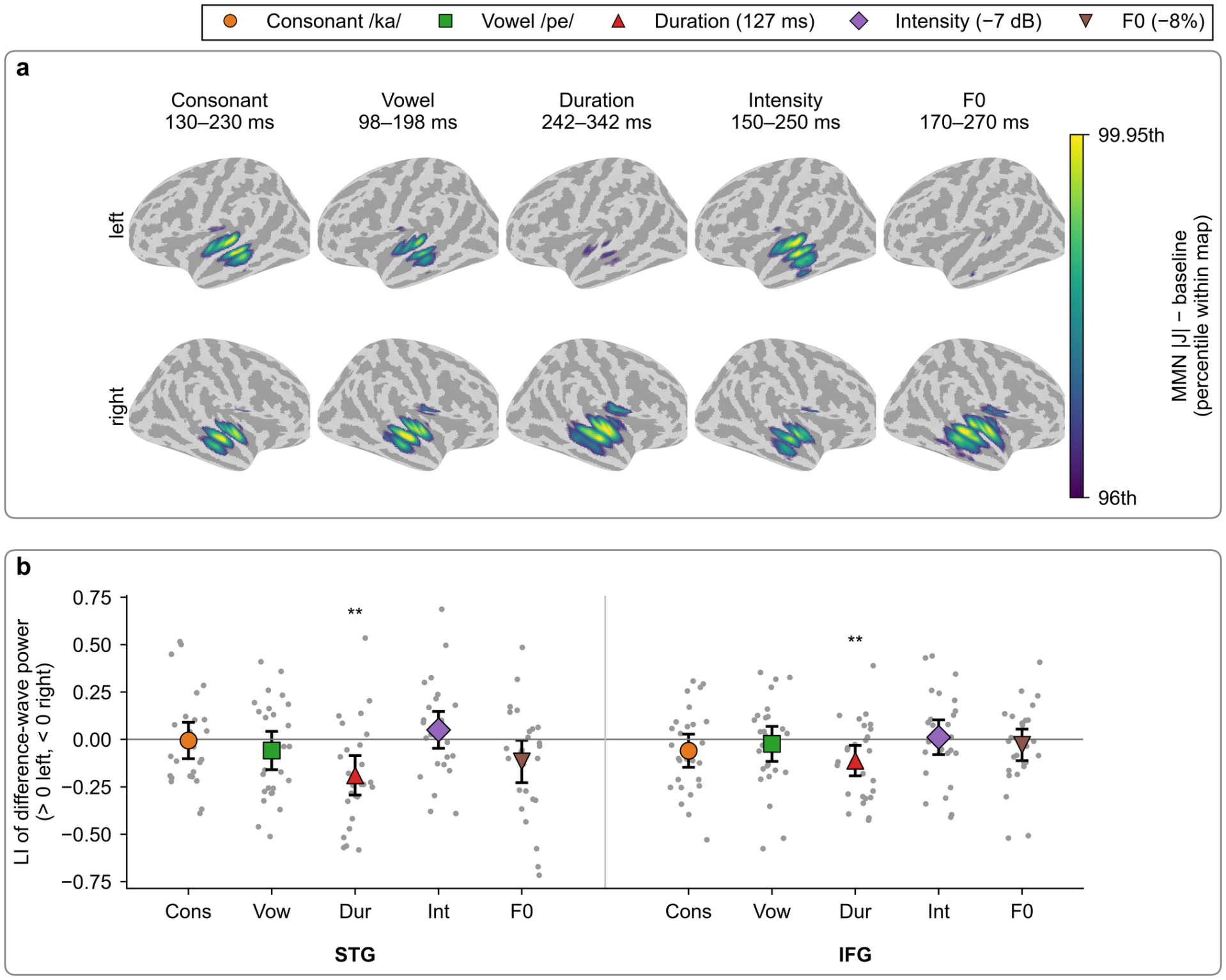
Source-level mismatch responses (eLORETA, gradiometers). (a) Group-mean |J| of the difference wave in each deviant’s window minus the pre-stimulus level (−100 to 0 ms), on the inflated fsaverage cortex. Color limits are set per map (96th–99.95th percentile), so the maps show where each deviant’s response is strongest; response strength can be compared from the 99.95th percentiles (Consonant 5.34, Vowel 7.69, Duration 7.29, Intensity 5.44, F0 4.69 a.u.). (b) Lateralization index (LI) of difference-wave power in STG and IFG (> 0 left, < 0 right) for each participant (gray), with the group mean and 95% CI. Asterisks: LI different from zero (BH-FDR, ** q < .01). Values in Table 3.

**Table 3.** Source lateralization of difference-wave power (eLORETA)

| **Deviant** | **STG LI** | **STG 95% CI** | **STG dz** | **STG q** | **STG BF<sub>10</sub>** | **IFG LI** | **IFG 95% CI** | **IFG dz** | **IFG q** | **IFG BF<sub>10</sub>** |
|---|---|---|---|---|---|---|---|---|---|---|
| Consonant | −0.01 | [−0.10, +0.09] | −0.02 | .905 | 0.21 | −0.06 | [−0.15, +0.03] | −0.27 | .347 | 0.49 |
| Vowel | −0.06 | [−0.16, +0.04] | −0.23 | .490 | 0.38 | −0.02 | [−0.12, +0.07] | −0.10 | .600 | 0.23 |
| Duration | **−0.19** | **[−0.29, −0.08]** | **−0.72** | **.002** | **35.6** | **−0.11** | **[−0.19, −0.03]** | **−0.55** | **.008** | **5.6** |
| Intensity | +0.05 | [−0.05, +0.15] | 0.20 | .596 | 0.34 | +0.01 | [−0.08, +0.10] | 0.05 | .798 | 0.21 |
| F0 | −0.12 | [−0.23, −0.004] | −0.41 | .084 | 1.4 | −0.03 | [−0.11, +0.05] | −0.14 | .486 | 0.26 |

*Note. LI = (L − R)/(L + R) of \|J\|<sup>2</sup> (> 0 left, < 0 right). One-sample t tests against zero (df = 26). q: BH-FDR over the two ROIs; BF<sub>10</sub>: JZS Bayes factor. n = 27. Bold: q < .05.*

### Source lateralization

To measure hemispheric asymmetry, we computed the LI between the left and right ROIs (STG and IFG) for all five deviants (Table 3; Figure 2b). Only the duration MMNm was lateralized. It was right-weighted in both STG (LI = −0.19, q = .002, BF₁₀ = 35.6) and IFG (LI = −0.11, q = .008, BF₁₀ = 5.6). The F0 MMNm showed a small rightward shift in STG (p = .042), but this did not survive correction (q = .084, BF₁₀ = 1.4). It showed no detectable lateralization in IFG (q = .49). The consonant, vowel and intensity responses showed no detectable lateralization in either ROI (q ≥ .35, BF₁₀ ≤ 0.49). There was moderate evidence for no lateralization (BF₀₁ > 3) for the consonant in STG (BF₀₁ = 4.9) and for the vowel, intensity and F0 responses in IFG (BF₀₁ = 3.9–4.8). The evidence was inconclusive for the vowel, intensity and F0 responses in STG and for the consonant in IFG (BF₀₁ = 0.7–2.9).

LI differed between deviants in STG (F(3.30, 85.7) = 4.99, ε = .82, p = .002, η²p = .16; Holm p = .005 over the two regions) but not in IFG (F(2.96, 77.1) = 1.90, ε = .74, Holm p = .137; Table 2). In the STG pairwise tests, the duration MMNm was more right-weighted than the intensity MMNm (ΔLI = −0.24 [−0.38, −0.10], Holm p = .013). No other pair differed after correction (Holm p ≥ .070).

Because the duration response occurred later than the others, the LIs were also compared within the duration window (242–342 ms). In this window, the responses to the standards were themselves right-weighted. Each deviant had its own matched set of standard trials, giving five sets. In STG, LI ranged from −0.08 to −0.14 and was significant for all sets except the one matched to the vowel deviant (q = .052; other sets q < .05). In IFG, LI ranged from −0.11 to −0.18 and was significant for all sets except the one matched to the duration deviant (q = .062; other sets q < .01). The consonant, vowel and intensity difference waves showed no detectable lateralization in either region (|LI| ≤ 0.05, q ≥ .42). The F0 difference wave was right-weighted in STG (LI = −0.12 [−0.21, −0.03], q = .030) but showed no detectable lateralization in IFG (q = .42). In STG, the duration response was more right-weighted than the consonant (ΔLI = −0.16 [−0.28, −0.04]) and intensity responses (ΔLI = −0.17 [−0.29, −0.04]; Holm p = .036 each), but not reliably more than the vowel (Holm p = .094) or F0 responses (Holm p = .23). In IFG, no comparison survived correction (Holm p ≥ .098). With offsets aligned, the duration response remained right-weighted in STG (LI = −0.19, p < .001) and IFG (LI = −0.11, p = .017). It was more right-weighted than the simulated offset difference in STG (ΔLI = −0.13, p = .009) but not significantly so in IFG (ΔLI = −0.06, p = .12). The time course of each deviant’s LI is shown in Figure S1.

### Source theta dynamics

To examine phase-locked activity, we compared theta (4–8 Hz) ITPC between each deviant and its matched standard in all four ROIs (Table 4; Figure 3). The vowel deviant increased ITPC in all four ROIs (Δ = 0.055–0.119, q ≤ .002). The duration deviant increased ITPC in right STG (Δ = 0.113, q = .001) and in left and right IFG (Δ = 0.025–0.029, q ≤ .027), but not in left STG (q = .45). The consonant deviant increased ITPC in left IFG (Δ = 0.057, q < .001) and left STG (Δ = 0.048, q = .036), and the F0 deviant in right IFG only (Δ = 0.035, q = .011). The intensity deviant did not increase ITPC in any ROI (q ≥ .060). Figure 3 shows the time courses.

**Figure 3.**
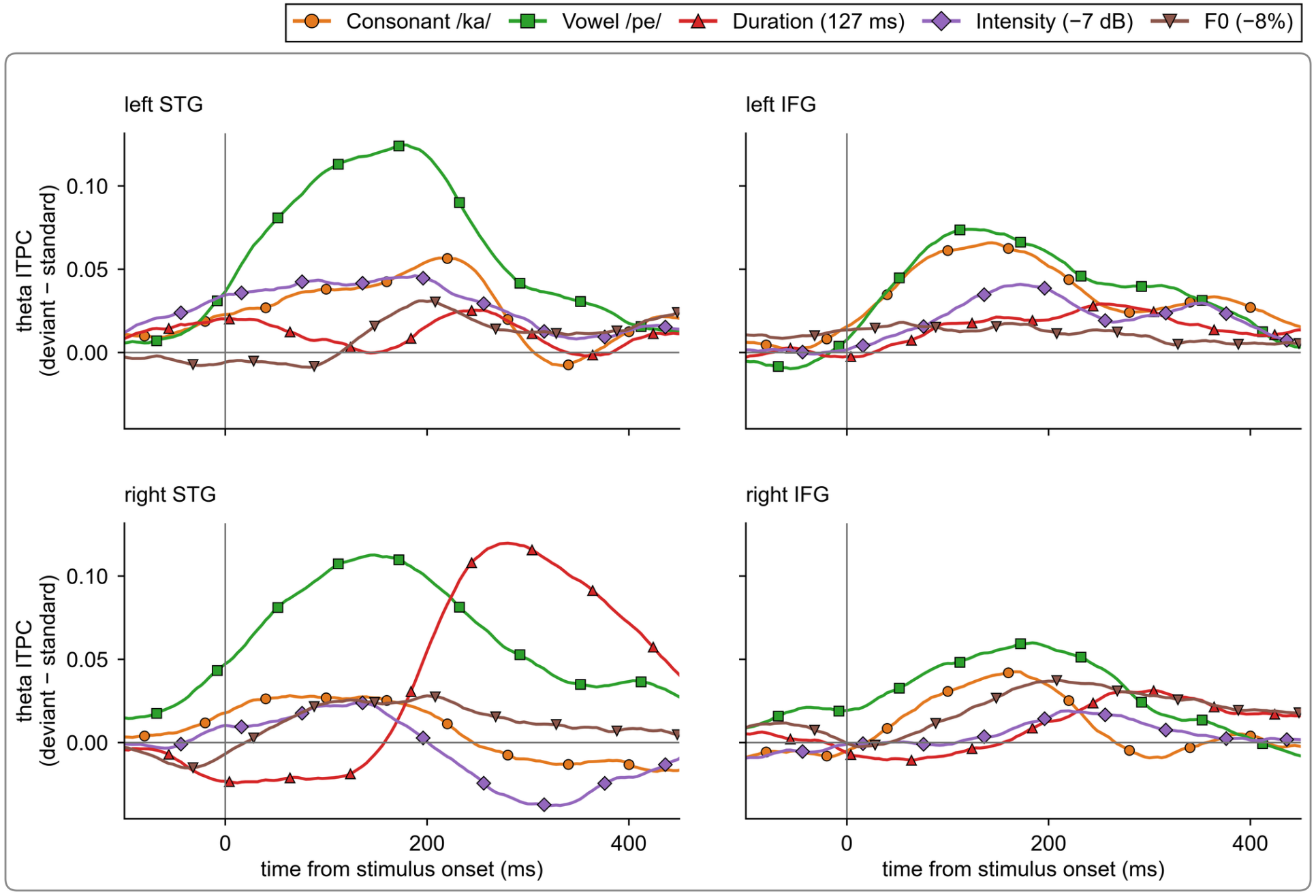
Source-level theta phase consistency. Theta (4–8 Hz) ITPC, deviant minus matched standard, in left (top) and right (bottom) STG and IFG. Increases that begin before stimulus onset reflect temporal smoothing by the wavelets. Values in Table 4.

**Table 4.** Source theta (4–8 Hz) ITPC: deviant minus matched standard.

| **Deviant** | **STG L** | **STG R** | **IFG L** | **IFG R** |
|---|---|---|---|---|
| Consonant | **.048\* (0.48)** | .021 (0.24) | **.057\*\*\* (0.94)** | .036 (0.38) |
| Vowel | **.119\*\*\* (0.85)** | **.108\*\*\* (0.83)** | **.070\*\* (0.66)** | **.055\*\* (0.67)** |
| Duration | .014 (0.15) | **.113\*\* (0.79)** | **.025\* (0.56)** | **.029\* (0.48)** |
| Intensity | .041 (0.49) | .000 (0.00) | .034 (0.44) | .014 (0.27) |
| F0 | .025 (0.43) | .023 (0.31) | .013 (0.30) | **.035\* (0.64)** |

*Note. Mean difference (dz) in each deviant’s window. Paired t tests (df = 26), BH-FDR over the four ROIs: \* q < .05, \*\* q < .01, \*\*\* q < .001. n = 27. Bold: q < .05.*

Within each deviant, we then compared the ITPC increase between the left and right ROIs. The duration increase was larger in right than in left STG (ΔITPC = −0.099 [−0.165, −0.033], q = .025, BF₁₀ = 8.4). No other deviant showed a hemispheric difference in STG (q ≥ .28), and no deviant showed one in IFG (q ≥ .42).

The magnitude of the ITPC increase differed between deviants in STG (F(2.67, 69.5) = 8.54, ε = .67, η²p = .25, Holm p < .001 over the two regions) and in IFG (F(2.80, 72.8) = 3.80, ε = .70, η²p = .13, Holm p = .016; Table 2). In STG, the vowel increase was larger than the consonant, intensity and F0 increases (Holm p ≤ .004) but did not differ from the duration increase (Holm p = .34). In IFG, no pair differed after correction (Holm p ≥ .07).

The hemispheric balance of the ITPC increase also differed between deviants in STG (Deviant × Hemisphere: F(2.67, 69.3) = 4.96, ε = .67, p = .005, η²p = .16; Holm p = .010) but not in IFG (F(3.46, 90.0) = 1.23, ε = .87, Holm p = .303). In STG, the duration increase was more right-weighted than the consonant (Holm p = .026, BF₁₀ = 15) and intensity increases (Holm p = .030, BF₁₀ = 12), but not reliably more than the F0 (Holm p = .12, BF₁₀ = 3.4) or vowel increases (Holm p = .24, BF₁₀ = 1.7). The consonant, vowel, intensity and F0 increases did not differ from one another (Holm p = 1.00, BF₁₀ = 0.21–0.47).

Theta power rose relative to the standard for the vowel deviant in left and right STG (+18 and +34 percentage points, q = .014) and for the duration deviant in right STG (+18 points, q = .002). No other deviant–ROI combination changed (q ≥ .084). The power increase differed between deviants in STG (F(2.09, 54.3) = 7.23, ε = .52, p = .001, η²p = .22; Holm p = .003) but not in IFG (F(3.23, 84.0) = 1.52, Holm p = .212; Table 2). In STG, the vowel and duration increases were each larger than the intensity and F0 increases (Holm p ≤ .044); the other pairs did not differ (Holm p ≥ .18).

Unlike ITPC, theta power showed no detectable hemispheric weighting. The duration increase was larger in right than in left STG only before correction (Δ = −11.5 points [−21.6, −1.5], p = .026, q = .13, BF₁₀ = 2.1), no other deviant showed a hemispheric difference in either region (q ≥ .41), and the hemispheric balance did not differ between deviants (Holm p ≥ .554).

### Effective connectivity

For every deviant, model comparison favored deviance modulation of both forward and backward connections (expected frequency .77–.93), in both hemispheres (.80–.93), and of all three lateral pairs (.68 –.76; pxp = 1.00, BOR ≤ .001 for every winning model; Table S1). When models with and without lateral modulation were inverted separately, the model with lateral modulation was favored only for the intensity deviant (pxp = .99, BOR = .01; other deviants pxp = .52–.73, BOR = .51–.81).

No connection within a hemisphere was modulated with strong evidence (Pp > .95; Figure 4), but two deviants showed positive evidence (Pp > .75). The duration deviant weakened forward STG → IFG coupling in both hemispheres (left −0.21, Pp = .92; right −0.24, Pp = .94) and strengthened backward IFG → STG coupling in the right hemisphere (+0.24, Pp = .93). The intensity deviant weakened forward A1 → STG coupling in the left hemisphere (−0.23, Pp = .89).

**Figure 4.**
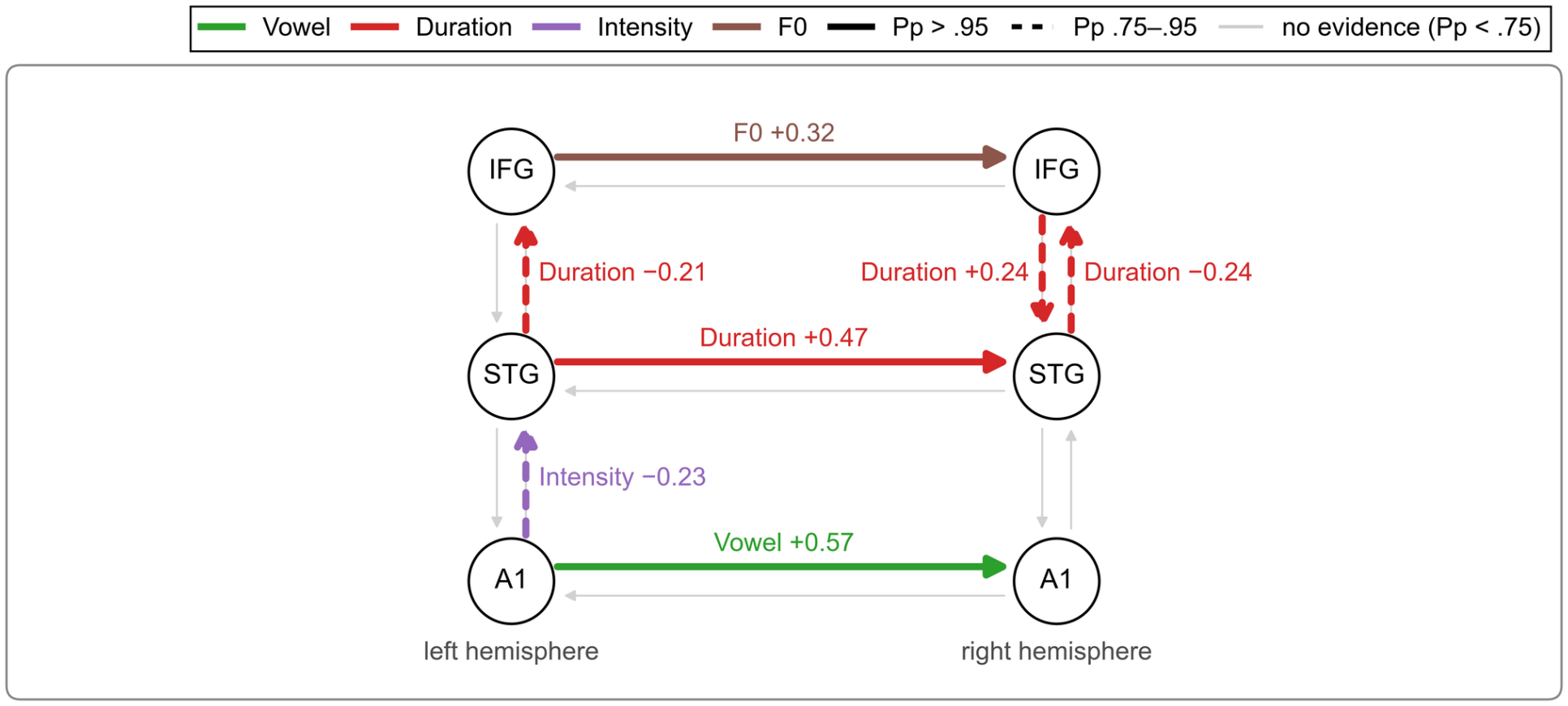
Deviance-related changes in effective connectivity (dynamic causal modeling). Six sources (A1, STG and IFG in each hemisphere) were connected forward, backward and laterally between homologous regions; deviance could modulate all 14 connections (fitting window 0–450 ms after stimulus onset). Colored arrows: group-level coupling changes (PEB with Bayesian model reduction and averaging) with Pp > .75, labeled with the deviant and the posterior mean (positive = strengthened, negative = weakened); solid, Pp > .95; dashed, Pp .75–.95. Gray: connections without evidence of modulation. The consonant deviant modulated no connection with Pp > .75. Model comparison results are given in Table S1. n = 28.

Between the hemispheres, three deviants strengthened a left → right connection with strong evidence: the vowel deviant between the A1s (+0.57, Pp > .99), the duration deviant between the STGs (+0.47, Pp > .99) and the F0 deviant between the IFGs (+0.32, Pp = .98). The consonant deviant modulated no connection with Pp > .75. The intensity deviant modulated no lateral connection at that level (highest Pp = .68), although it was the only deviant for which the separate inversions favored lateral modulation.

In the pairwise comparisons between deviants, only duration versus F0 reached strong evidence, on two connections. Compared with the F0 deviant, the duration deviant had weaker left STG → IFG coupling (difference −0.46, Pp = .97) and stronger left → right STG coupling (+0.60, Pp = .96).

## Discussion

Both acoustic and linguistic accounts propose that the two hemispheres divide speech cues between them, either by spectrotemporal resolution (Poeppel, 2003; Zatorre et al., 2002) or by linguistic function (Näätänen et al., 1997; Sammler et al., 2015). We tested whether this hemispheric division holds for mismatch responses to segmental and non-segmental changes within a single syllable. At the source level, most deviants were not lateralized: only the duration MMNm was right-weighted (in both STG and IFG), whereas the consonant, vowel, intensity and F0 responses showed no reliable lateralization. Across deviants, the lateralization index differed in STG, with no detectable effect of deviant type in IFG, and the duration response had the strongest right weighting.

### Duration: a right-weighted response

The duration response was right-weighted in both STG and IFG. Right-weighted responses have also been reported for shortened tones in MEG (Hsiao et al., 2009; Lin et al., 2007), for scanner noise in fMRI and MEG (Mathiak et al., 2002) and for pseudowords in the EEG of German listeners (Kirmse et al., 2008). Other fMRI evidence is less consistent. Shortened tones activated right superior temporal cortex only at a medium size of change in one study (Rinne et al., 2005), and activation to duration changes was bilateral or biased to the left in another (Molholm et al., 2005).

Studies of Finnish listeners also differ, showing either more left-hemisphere activity in group-average source maps (Sorokin et al., 2010) or no lateralization of dipole strengths (Kuuluvainen et al., 2014). Vowel length distinguishes words in Finnish, and experience with it enhances the duration MMN (Ylinen et al., 2006) and shifts it toward the left (Kirmse et al., 2008). German listeners may instead have processed the same change as word stress, which is a prosodic feature (Kirmse et al., 2008). Most of our participants also spoke languages that contrast vowel length. However, the standard /pa/ already had a short vowel, so shortening it did not create a vowel-length contrast, and we interpret the response as one to a prosodic cue.

Prosody perception engages right-hemisphere pathways that connect temporal with inferior frontal and premotor regions (Sammler et al., 2015), which could explain why both STG and IFG were right-weighted. Prosodic role alone is not a sufficient explanation, however, because intensity and F0 are also prosodic cues and their responses were not reliably lateralized. Timing may explain the difference. The intensity and F0 changes were present from the start of the sound or of voicing, whereas the shortened syllable matched the standard for its first 122 ms. Detecting it required integration across most of the syllable, which favors the 150–250 ms windows proposed for the right auditory cortex (Poeppel, 2003). In fMRI, slowly modulated non-speech sounds also preferentially drove the right superior temporal sulcus, although the hemispheric difference was not significant in STG (Boemio et al., 2005). An account based on fine temporal resolution would predict left weighting (Zatorre et al., 2002), which we did not find. Duration may have produced the clearest asymmetry because it combined a prosodic cue with a need for long integration.

Theta ITPC supported this interpretation. Theta sampling, at about the rate of syllables, is proposed to dominate in the right auditory cortex (Giraud & Poeppel, 2012), and the duration increase was larger on the right in STG, with no detectable hemispheric difference in IFG. Theta phase locking to shortened tones was also stronger over the right temporal region in an earlier MEG study (Hsiao et al., 2009). An added evoked response can also raise ITPC (Sauseng et al., 2007), however, so the theta result may partly repeat the asymmetry in source power.

Late timing and offset responses may also have contributed. The duration window (242–342 ms) falls after the 167-ms standard ends, and the responses to the standards were themselves right-weighted in that window, probably because of late obligatory or offset activity. This activity should largely cancel for the other deviants, which were as long as the standard, but some of it may have remained for the duration deviant, which ended 40 ms earlier. The right weighting remained when the offsets of the two syllables were aligned, and in STG it exceeded that of a simulated offset difference. An offset difference alone is therefore unlikely to explain the asymmetry in STG, but its contribution in IFG remains uncertain. A control sequence would be needed to separate deviance detection from offset and adaptation effects. In a multi-feature study with such a control, the genuine duration MMN was smaller and later than the classic one (Widmann et al., 2026).

### F0: a weak rightward trend

Both accounts predicted right weighting for F0, which the acoustic account links to finer spectral resolution in the right auditory cortex (Zatorre & Belin, 2001; Zatorre et al., 2002). Our data gave only tentative support. The rightward shift in STG did not survive correction in the F0 deviant’s own window, and the Bayes factor was inconclusive. A shift of similar size did survive correction in earlier and later windows of the time-course analysis (Figure S1), which suggests a small asymmetry that the primary test was not sensitive enough to confirm. Studies using F0 changes of the same size in syllables also found no clear right weighting. Dipole strengths did not differ between the hemispheres (Kuuluvainen et al., 2014), and group-average source maps leaned slightly to the left for speech but to the right for non-speech sounds (Sorokin et al., 2010).

The nature of the change may explain why the effect was small. Lowering the F0 of the whole syllable by 8% (about 1.4 semitones) produced the weakest response in STG. Intonation in speech typically spans more than half an octave (Zatorre et al., 2002), so this change was small by comparison, and it shifted the level of the pitch without adding a contour that could carry meaning. Stronger right temporo-frontal involvement has been found when listeners judged whether a pitch contour signaled a statement or a question (Sammler et al., 2015). Passive listening can also engage right auditory and frontal regions, but in that study the deviant tones violated a melody that the participants had practiced on the piano for two weeks (Lappe et al., 2013). Right-hemisphere pitch processing may be strongest when the change is meaningful or part of a learned pattern. For a small shift in an isolated syllable, a weak rightward trend is therefore a plausible result.

### Intensity: no detectable lateralization

Only the linguistic account predicted right weighting for intensity, because intensity contributes to prosody (Kuuluvainen et al., 2014; Tervaniemi & Hugdahl, 2003). The acoustic account makes no clear prediction, since a drop in level from sound onset requires neither fine spectral resolution nor a long integration window. The intensity response showed no detectable lateralization and was less right-weighted in STG than the duration response. A prosodic role may therefore not be enough to produce right weighting when the change can be detected immediately. Earlier findings also give little support for right weighting in speech. Source maps showed no visible asymmetry for intensity changes in syllables (Sorokin et al., 2010), and dipole strengths tended to be larger on the right only for non-speech sounds (Kuuluvainen et al., 2014). In scanner noise, quieter deviants activated both auditory cortices, with a larger response in the left secondary auditory cortex (Mathiak et al., 2002).

The intensity response may also reflect processes other than deviance detection. Quieter tones evoke a smaller N100m (Rosburg, 2003), so our deviant, which was 7 dB below the standard, probably evoked a weaker obligatory response. This could produce a clear difference wave at the sensors without a consistent mismatch response, which may be why intensity was the only deviant that did not significantly increase theta ITPC in any region. In a multi-feature study of tones that controlled for adaptation, no genuine MMN was found for louder deviants (Widmann et al., 2026). The authors suggested that intensity may become an unreliable cue when other features, such as duration, vary in the same sequence, as they did here. The intensity response is therefore a weak test of the linguistic account.

### Segmental changes: no detectable left weighting

Both accounts predicted left weighting for the consonant. For the vowel, the linguistic account predicted left weighting (Näätänen et al., 1997) and the acoustic account predicted right weighting (Giraud & Poeppel, 2012; Zatorre et al., 2002). Neither response showed detectable lateralization in STG or IFG. The consonant change increased theta ITPC only in the left hemisphere, but the increase did not differ significantly between the hemispheres, so this pattern alone does not show left weighting. The left-hemisphere advantage for short speech segments has been linked to gamma activity (Giraud & Poeppel, 2012), which our theta measures do not capture.

Earlier findings are mixed for both cues. Consonant changes produced larger EEG responses over the left hemisphere in one study (Becker & Reinvang, 2007) but nearly symmetrical responses in another (Takegata et al., 2003). For the same consonant contrast as ours (/pa/ to /ka/), the MMNm source was stronger on the left in silence, but in background noise the response decreased on the left and increased on the right (Shtyrov et al., 1998). For vowels, the response was larger on the left when the deviant was a native prototype (Näätänen et al., 1997), and group-average source maps also showed more left-hemisphere activity (Sorokin et al., 2010). In the closest MEG study, however, neither consonant nor vowel changes were lateralized within the speech condition (Kuuluvainen et al., 2014).

Several features of our design may have reduced left weighting. The participants ignored the syllables. In the dual-stream model, the ventral processing of speech sounds is largely bilateral, and left dominance arises in the dorsal stream for tasks that require explicit sublexical decisions (Hickok & Poeppel, 2007). This cannot be the full explanation, because left weighting has also been found in participants who ignored the sounds (Näätänen et al., 1997; Shtyrov et al., 1998). For vowels, stimulus length may also matter, since most studies reporting left weighting used longer sounds than our 167-ms syllables (Kuuluvainen et al., 2014). Finally, both segmental changes were large acoustic changes, and each category was represented by one token. The MMN can reflect acoustic differences (Sharma et al., 1993) as well as phonetic information (Silva et al., 2017; Winkler et al., 1999), and the two cannot be separated here. When vowels were spoken by different speakers, so that the acoustic input varied within each category, the MMNm was lateralized to the left (Näätänen et al., 2019). A strong acoustic contribution may therefore have masked a left-weighted phonetic response in our data.

### Implications for the two accounts

The results fit neither account fully. The acoustic account predicted left weighting for the consonant and right weighting for the vowel and F0. Only F0 shifted in the predicted direction, and only as a trend. For duration, this account allowed either side, and the right weighting we found agrees with long integration windows in the right hemisphere (Poeppel, 2003), but not with finer temporal resolution in the left (Zatorre et al., 2002). A later version of the integration-window proposal is closer to our findings. Hickok and Poeppel (2007) suggested that integration over longer timescales takes place mainly in the right hemisphere, whereas integration over shorter timescales may be more bilateral. This version predicts right weighting for a change that must be integrated over most of the syllable, and it does not require left weighting for a rapid consonant change. The consonant result is compatible with it, although the absence of detectable lateralization does not by itself show bilateral processing. The linguistic account predicted left weighting for the consonant and vowel and right weighting for the prosodic cues. The duration response agreed with this prediction and F0 showed a trend, but intensity, the consonant and the vowel showed no detectable lateralization. Duration was therefore the only cue with a clear asymmetry, and both accounts can explain it. Response size does not explain this pattern, because the vowel change elicited the strongest source response without detectable lateralization, whereas the F0 change elicited the weakest and still showed a rightward trend.

### Response timing

Measured from each deviant’s own deviance onset, the vowel response was earlier than the consonant, intensity and F0 responses but not reliably earlier than the duration response. An earlier multi-feature EEG study of syllables found a similar order, with the earliest response to vowel duration, the latest to the consonant, and an earlier response to the vowel than to the frequency change (Pakarinen et al., 2009). MMN latency generally shortens as the deviance grows (Näätänen et al., 2007), and this has been shown for vowel and pitch changes in speech sounds (Pakarinen et al., 2013). The early vowel response may therefore reflect the large change in formant pattern. Size is a less likely explanation for the early duration response, because MMN latency did not vary with the size of duration or intensity changes in the same study (Pakarinen et al., 2013). STG and IFG responses had similar latencies for every deviant. This does not show that the two regions were active at the same time, because source estimates spread between neighboring regions and could hide a short delay.

### Effective connectivity

We used DCM to test how auditory and frontal regions influence one another when a syllable changes. For every deviant, the best model allowed both forward and backward connections to change in both hemispheres. This agrees with earlier DCM studies of tones (Garrido et al., 2008, 2009) and with evidence that backward connections are needed to explain the later part of the response (Garrido et al., 2007). The best models in the 2008 and 2009 studies also included changes within A1. Ours did not, so some effects we assign to connections between regions may arise within A1.

Within the hemispheres, the evidence for single connections was modest. The duration deviant weakened forward STG-to-IFG connections, as reported for frequency deviants (Garrido et al., 2009). It also strengthened feedback from right IFG to right STG, whereas an earlier tone study found weaker feedback on this connection (Garrido et al., 2008). The direction of such changes is difficult to interpret, because backward connections target both excitatory and inhibitory populations (Garrido et al., 2009).

The strongest evidence was for left-to-right connections between the hemispheres: A1 for the vowel, STG for duration and IFG for F0. For duration and F0, the connection led to a right-hemisphere region where theta ITPC also increased. Other studies do not show a consistent left-to-right pattern. Duration changes in tones increased connectivity within and between the auditory regions, but not specifically from left to right (Valt et al., 2024), and vowel changes that altered a word weakened the right-to-left STG connection (Schofield et al., 2009).

A stronger left-to-right connection does not mean that a response is lateralized. The vowel deviant had numerically the largest such effect, but its response showed no detectable lateralization. The evidence also depended on how the models were compared. Models derived from the full model favored lateral changes for every deviant, whereas separately fitted models favored them only for intensity, which showed no positive evidence for any single lateral connection. The sources had fixed locations in a template head model, and the duration response included the offset difference described above. The left-to-right effects therefore need to be tested in new data.

### Limitations

First, the sequence had no control condition for adaptation, so the responses may combine adaptation with genuine deviance detection (Widmann et al., 2026). Second, each category was represented by one token, and the changes differed in size and timing as well as in cue type. Because we did not measure behavioral discrimination, we could not match the changes for difficulty. Third, without non-speech sounds, we cannot tell whether the right weighting for duration is specific to speech. Fourth, the source-level tests had 80% power only for effects of dz ≥ 0.56, so smaller asymmetries may have been missed. Fifth, source strength in STG and IFG did not differ significantly between any deviant and its standard. The evidence that a mismatch response occurred therefore comes from the sensor-level tests, and the source results describe the hemispheric balance of the difference wave. Finally, eLORETA estimates spread between neighboring regions (Hauk et al., 2022), so the right weighting in IFG may partly reflect activity in STG.

## Conclusion

When five changes to one syllable were compared in the same listeners, only the change in duration produced a clearly lateralized mismatch response. The shortened syllable elicited a right-weighted response in STG and IFG and a larger theta ITPC increase in right than in left STG. A simulated offset difference did not account for the right weighting in STG, although its contribution in IFG remained uncertain. F0 showed a weak rightward trend, and the consonant, vowel and intensity responses showed no detectable lateralization. The hemispheres therefore did not divide these cues along segmental and non-segmental lines, and neither the acoustic nor the linguistic account explained the full pattern. The right weighting for duration may reflect the combination of a prosodic cue and the need to integrate sound over most of the syllable. Future studies could test this by adding a control for adaptation and offset responses, non-speech sounds and several tokens of each syllable. The source, theta and connectivity profiles reported here provide a basis for such comparisons.

## Acknowledgments

We thank the participants for their time and cooperation.

## Funding

This work was supported by the Cognitive Science Research Initiative (CSRI), Department of Science and Technology (DST), Government of India (grant no. DST/CSRI/2021/287(G)), awarded to Dr. Aravind Kumar Rajasekaran. The funder had no role in study design, data collection, analysis, interpretation, writing or the decision to publish.

## CRediT authorship contribution statement

**Rao Murali Pradyumna:** Data curation, Formal analysis, Investigation, Methodology, Writing – original draft, Writing – review & editing. **Mariyappa Narayanan:** Conceptualization, Data curation, Formal analysis, Methodology, Resources, Software, Supervision, Writing – original draft, Writing – review & editing. **Pradeep Yuvaraj:** Conceptualization, Methodology, Project administration, Resources, Supervision, Writing – review & editing. **Sanjib Sinha:** Conceptualization, Data curation, Investigation, Methodology, Supervision, Writing – review & editing. **Ravindranadh Chowdhary Mundlamuri:** Conceptualization, Data curation, Investigation, Methodology, Supervision, Writing – review & editing. **Raghavendra Kenchaiah:** Conceptualization, Data curation, Investigation, Methodology, Supervision, Writing – review & editing. **Ajay Asranna:** Conceptualization, Data curation, Investigation, Methodology, Supervision, Writing – review & editing. **Lakshminarayanapuram Gopal Viswanathan:** Conceptualization, Data curation, Investigation, Methodology, Supervision, Writing – review & editing. **Thennarasu Kandavel:** Conceptualization, Methodology, Supervision, Writing – review & editing. **Aravind Kumar Rajasekaran:** Conceptualization, Formal analysis, Funding acquisition, Investigation, Methodology, Project administration, Resources, Supervision, Validation, Writing – original draft, Writing – review & editing.

## Competing interests

The authors declare no competing interests.

## Data availability

The MEG and structural MRI datasets generated during this study are not publicly available because participants did not consent to public sharing of their neuroimaging data and the institutional ethics approval restricts open release.

## Code availability

Analysis code is available from the corresponding author on reasonable request.

## Use of artificial intelligence tools

During the preparation of this work, the authors used Claude (Anthropic) for language editing, grammar correction, manuscript formatting, and generating and correcting analysis code for batch processing. After using this tool, the authors reviewed and edited the content as needed and take full responsibility for the content of the article.

## Notes

### Competing Interest Statement

The authors have declared no competing interest.

