## Supplementary Figure S1 and Table S1 for "Hemispheric weighting of mismatch responses to five speech cues: An MEG study"

### **Supplementary material**

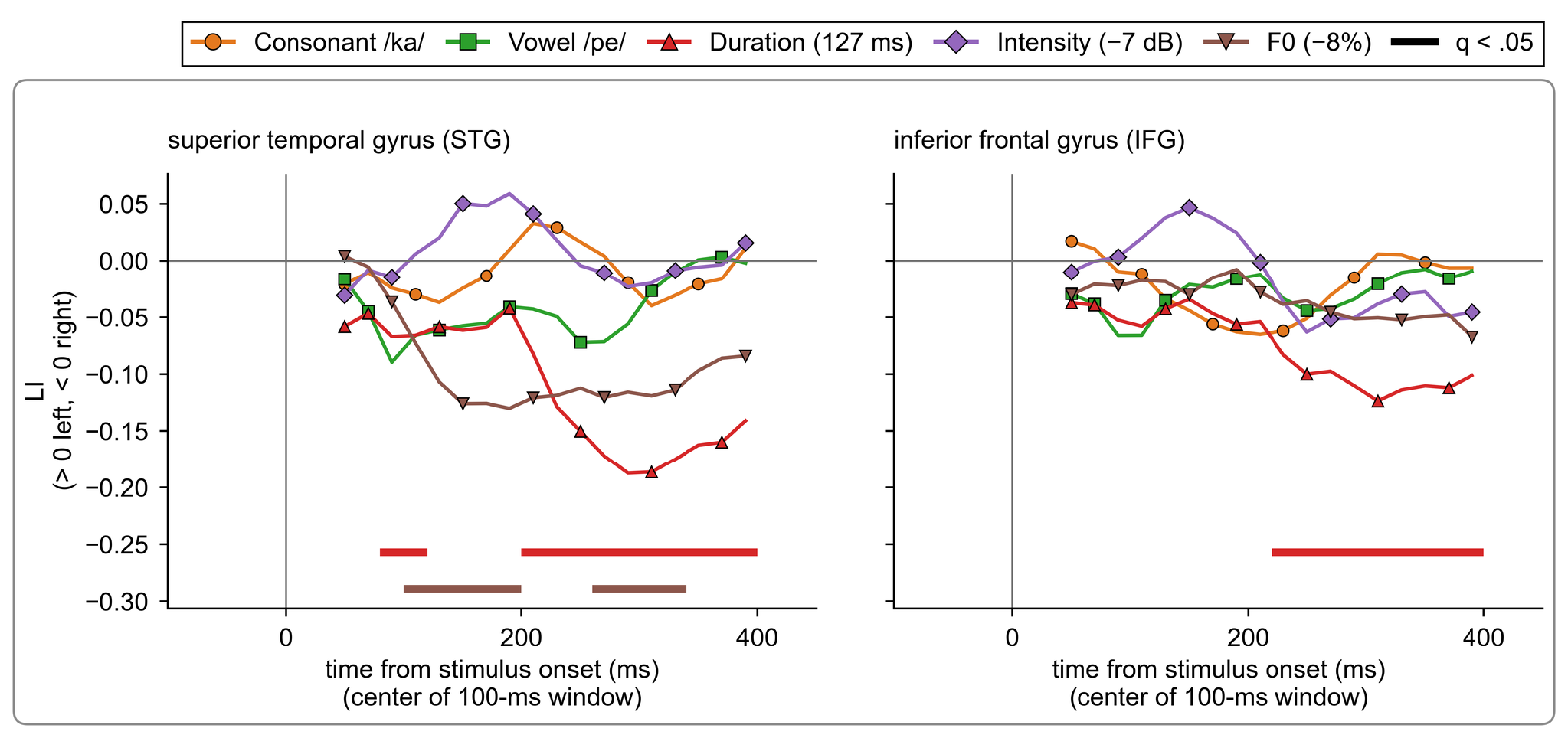

**Figure S1.** Time-resolved source lateralization of the mismatch response. LI (as in Table 3) of each deviant’s difference wave in STG (left) and IFG (right), computed in 100-ms windows stepped by 20 ms and plotted at the window center (n = 27); negative values indicate right-weighting. Colored bars: window centers at which the LI differed from zero (BH-FDR over window centers, q < .05), in the deviant’s color. In STG, the duration LI was significant briefly at centers 90–110 ms and continuously from 210 ms, and the F0 LI at 110–190 and 270–330 ms; in IFG, only the duration LI was significant, from 230 ms. Time is from stimulus onset; the duration deviance begins at 122 ms, the other deviances within 11 ms of stimulus onset. The small duration LI at centers 50–110 ms in STG (−0.05 to −0.07) is unlikely to reflect the duration change, because these windows include at most 38 ms after its onset. The LI in the duration window was more negative than at 0–100 ms in STG (ΔLI = −0.13, p = .020; paired t test) but not significantly so in IFG (ΔLI = −0.07, p = .051).

**Table S1.** Bayesian model selection for the dynamic causal models: expected model frequency for each deviant

| **Model** | **Consonant** | **Vowel** | **Duration** | **Intensity** | **F0** |
| --- | --- | --- | --- | --- | --- |
| *Vertical modulation: direction (model without lateral modulation)* | | | | | |
| Forward only | .07 | .03 | .04 | .06 | .12 |
| Backward only | .04 | .03 | .05 | .04 | .11 |
| Forward and backward | .89 | .93 | .91 | .90 | .77 |
| *Vertical modulation: hemisphere (model without lateral modulation)* | | | | | |
| Left only | .11 | .03 | .10 | .03 | .07 |
| Right only | .08 | .03 | .06 | .07 | .08 |
| Both hemispheres | .80 | .93 | .83 | .89 | .85 |
| *Lateral modulation: modulated pairs (full model)* | | | | | |
| None | .03 | .03 | .04 | .03 | .03 |
| A1 | .05 | .03 | .05 | .03 | .03 |
| STG | .03 | .03 | .04 | .06 | .03 |
| IFG | .03 | .03 | .03 | .03 | .07 |
| A1 + STG | .07 | .04 | .05 | .04 | .04 |
| A1 + IFG | .07 | .04 | .04 | .05 | .05 |
| STG + IFG | .03 | .03 | .04 | .04 | .05 |
| A1 + STG + IFG | .68 | .76 | .71 | .72 | .69 |
| *Separately inverted models* | | | | | |
| Without lateral modulation | .36 | .39 | .47 | .20 | .34 |
| With lateral modulation | .64 | .61 | .53 | .80 | .66 |
| pxp, with lateral modulation | .69 | .63 | .52 | .99 | .73 |
| BOR | .58 | .67 | .81 | .01 | .51 |

*Note. Random-effects Bayesian model selection over models obtained by Bayesian model reduction; fitting window 0–450 ms. Direction and hemisphere comparisons use the separately inverted model without lateral modulation; lateral comparisons use the full model. In each of the three comparisons the winning model (forward and backward; both hemispheres; A1 + STG + IFG) had a protected exceedance probability (pxp) of 1.00 and a Bayesian omnibus risk (BOR) ≤ .001 for every deviant. Separately inverted models: comparison of the full model with the model without lateral modulation, each inverted on its own. n = 28.*
